# A single-molecule dual-mechanism payload: conjugation state from hidden variable to design variable in HER2-targeted degrader-antibody conjugates

**DOI:** 10.64898/2026.12.13.773180

**Authors:** Yuna He, Tong Li, Chi Han, Xin Yang, Mingwei Gao, Chaoguo Cao, Tianlei Li, Chen Bai, Chao Zhang, Xiuyun Sun, Yu Rao

## Abstract

The efficacy of antibody–drug conjugates (ADCs) is governed jointly by payload pharmacology and the intracellular processing of the conjugate, yet the two have long been designed in isolation: the activity of a free payload poorly predicts the potency of the resulting conjugate, constituting a blind spot in ADC optimization. To address this gap, we integrated GSPT1 molecular-glue degradation and mTOR inhibition into a single conjugatable chemical entity to generate a HER2-targeted degrader–antibody conjugate (DAC), achieving — to our knowledge for the first time — antibody conjugation and intracellular fate mapping of a single-molecule dual-mechanism (SMDM) payload that delivers two complementary pharmacological mechanisms through a single linker and a single internalization event. The resulting DACs retained GSPT1 degradation and mTOR-pathway suppression while displaying a conjugation-state-dependent receptor-processing phenotype: markedly increased hydrodynamic radius, enhanced internalization-associated signals and early HER2 protein downregulation that, under matched conditions, substantially exceeded that induced by trastuzumab or T-DXd. A matched control bearing an inactivating mutation in the GSPT1-degradation handle but retaining strong internalization (DAC290-ET) uncoupled this phenotype from payload pharmacology, establishing it as a conjugation-state-associated feature rather than a secondary consequence of payload activity. We further defined a quantitative conjugate/free-payload IC_50_ fold-change metric and revealed a cell-context-dependent potency decoupling: in several HER2-mid/low-expressing cells, DACs whose free payloads were weaker than DXd nonetheless outperformed T-DXd, reversing the potency ranking. To our knowledge, this is the first study to apply μMap proximity labeling with a DAC probe that retains full pharmacological activity (rather than a bare-antibody conjugate), identifying HGS, STX12 and VAMP3 as regulators of HER2 processing, with VAMP3 additionally influencing GSPT1 degradation — and thereby establishing a functional coupling between receptor processing and payload pharmacological output. Representative DACs elicited significant antitumor activity in HER2-high- and HER2-low-expressing xenograft models. Together, this work introduces an ADC optimization framework of co-designing payload pharmacology with intracellular delivery, providing a new conceptual basis and experimental entry point for overcoming the convergence of payload mechanisms and resistance pressures that currently limit the field.

## Introduction

Antibody–drug conjugate (ADC) development has long been guided by two separate logics: payloads are selected for the activity of their free molecules, whereas conjugates are evaluated by their overall phenotypes. For ADCs that depend on intracellular release, however, neither the intrinsic activity of the payload nor the average behavior of the conjugate determines efficacy; rather, it is the coordinated hand-off between the two inside the cell — any constraint in internalization, endosomal sorting, lysosomal processing or payload release can impair or even block the translation of activity into potency^1–3^. Clinically, the fragility of this coordinated hand-off has been repeatedly demonstrated: the payloads of approved ADCs are confined largely to microtubule inhibition and DNA damage^4,5^, and even ADCs targeting different antigens are exposed to convergent resistance pressures — cross-resistance emerges among antigen-targeted ADCs carrying topoisomerase-I inhibitors in resistant models^6,7,9^. A recent μMap-based HER2 interactome study further indicated that the receptor-processing network — including the E3 ligase WWP2 and the galectin family — can directly dictate HER2 stability and trastuzumab sensitivity; whether and how conjugated payloads, degrader payloads in particular, reshape this receptor-processing program remains unknown^8^. Meanwhile, a more subtle problem has long been overlooked: the activity of a free payload does not necessarily predict its cellular potency after conjugation^2,10,11^, and payload pharmacology versus the intracellular fate of the conjugate have largely been optimized as two independent questions — a blind spot in ADC design.

Diversifying payload mechanisms is a direct route to these challenges, and targeted protein degradation has opened an entirely new chemical space for ADC payloads. Beyond changing the payload target, integrating multiple pharmacological activities into a single conjugate is another viable path: conventional dual-payload ADCs must simultaneously control the conjugation stoichiometry, linker stability and release kinetics of two payloads on one antibody, posing substantial challenges to manufacturing and homogeneity^12,13^; a single-molecule dual-mechanism (SMDM) payload offers a more concise solution, encoding two complementary activities in a single chemical entity and delivering them synchronously through the same linker and the same internalization event. GSPT1, a key component of the translation termination complex, can be degraded by molecular-glue degraders via the CRBN E3 ubiquitin ligase complex^14,15^, and its antibody conjugate (ORM-5029) has entered clinical studies^16–18^, demonstrating the feasibility of antibody delivery of degrader payloads. mTOR, in turn, is a central kinase governing cell growth and protein synthesis^19^. The choice of mTOR as the second mechanism is deliberate: GSPT1 degradation pressures the translation-termination layer while mTOR inhibition clamps the growth-signaling layer; the two act on distinct pillars of tumor survival, and mTOR signaling intersects with HER2 signaling^20,21^ — making HER2 not only a delivery portal but also a mechanistic node that can be read out in parallel. We previously integrated GSPT1 degradation and mTOR inhibition into a single small molecule (the lead compound YB-3-17)^22^. Rather than claiming the dual-mechanism scaffold itself as the innovation, this study addresses three outstanding questions: first, whether this scaffold can retain its pharmacological output — GSPT1 degradation as the primary mechanism with mTOR-pathway modulation as secondary — after a conjugation handle is introduced; second, whether the conjugatable payload, once converted into a DAC, exhibits early-processing phenotypes that cannot be explained by free-payload potency or GSPT1 degradation alone; and third, whether a pharmacologically active DAC probe can be used to map its local proteome in situ and complete genetic validation.

A second root of the blind spot is that the payload has long been treated as a passenger after internalization — its pharmacological activity being regarded as the sole determinant of conjugate potency. In reality, a conjugate must traverse a productive-processing chain to reach its intracellular targets: antigen binding, internalization, endosomal sorting, lysosomal processing and payload translocation; any bottleneck restricts effective payload exposure — downregulation of SLC46A3 alone can inactivate certain non-cleavable maytansinoid conjugates by preventing payload metabolites from reaching the cytoplasm^3^. More importantly, conjugation is not a simple sum of its parts: drug conjugation can alter the hydrodynamic size and surface physicochemical properties of an antibody, thereby affecting its internalization behavior and intracellular distribution, and changes in linker and conjugation chemistry have been shown to reshape the internalization of antibody conjugates. Together, these findings point to a proposition that has not been systematically tested: can the payload — and the conjugation state — feed back on the trafficking fate of the receptor–conjugate complex and couple that fate to the pharmacological output after release? Answering this question requires a special probe — one that is both pharmacologically active as a conjugate and capable of labeling the local proteome around it in situ; the degrader–antibody conjugate (DAC) is the natural vehicle for this dual role. HER2 is both a mature ADC target antigen and a membrane receptor engaged in tumor signaling, providing an ideal model in which receptor processing and intracellular payload-target responses can be examined together^26,27^.

Here, using YB-3-17 as the lead^22^, we introduced an endogenous conjugation site through peripheral pharmacophore remodeling while preserving both activities, obtaining the conjugatable SMDM payloads YN-5-80 and YN-5-290 and constructing HER2-targeted DACs (**Fig. 1**). The resulting DACs retained GSPT1 degradation and mTOR-pathway suppression while displaying a pronounced conjugation-state-dependent phenotype: a substantially increased hydrodynamic radius relative to the bare antibody, enhanced internalization-associated signals, and early HER2 downregulation that neither free payloads nor the bare antibody could reproduce. A matched control retaining strong internalization but bearing an inactivated GSPT1-degradation handle (DAC290-ET) uncoupled this phenotype from payload pharmacology, establishing it as a conjugation-state-associated feature rather than a secondary consequence of payload activity. We further established a quantitative conjugate/free-payload IC_50_ fold-change metric and revealed cell-context-dependent potency decoupling: in several HER2-mid/low-expressing cells, DACs whose free payloads were weaker than DXd outperformed T-DXd, reversing the potency ranking. Mechanistically, to our knowledge, we are the first to use a DAC probe retaining full pharmacological activity (rather than a bare-antibody conjugate) for μMap proximity proteomics, directly charting the local proteome with an active conjugate. μMap has been applied to high-resolution analysis of cell-surface local microenvironments and extended to HER2 interaction networks and receptor trafficking^29,30^. On this basis, we identified and functionally validated endosomal-processing nodes — including HGS, STX12 and VAMP3 — that participate in DAC-mediated receptor processing (concurrently affecting the HER2 readout), establishing a functional coupling between receptor processing and payload pharmacological output. Representative DACs showed significant antitumor activity in HER2-high- and HER2-low-expressing xenograft models. In sum, this work pioneers an ADC optimization framework of co-designing payload pharmacology with intracellular delivery — payload selection should answer both what it does and how it is handled by the cell — providing a new conceptual basis and experimental entry point for overcoming the convergence of payload mechanisms and resistance pressures.

**Fig. 1.**
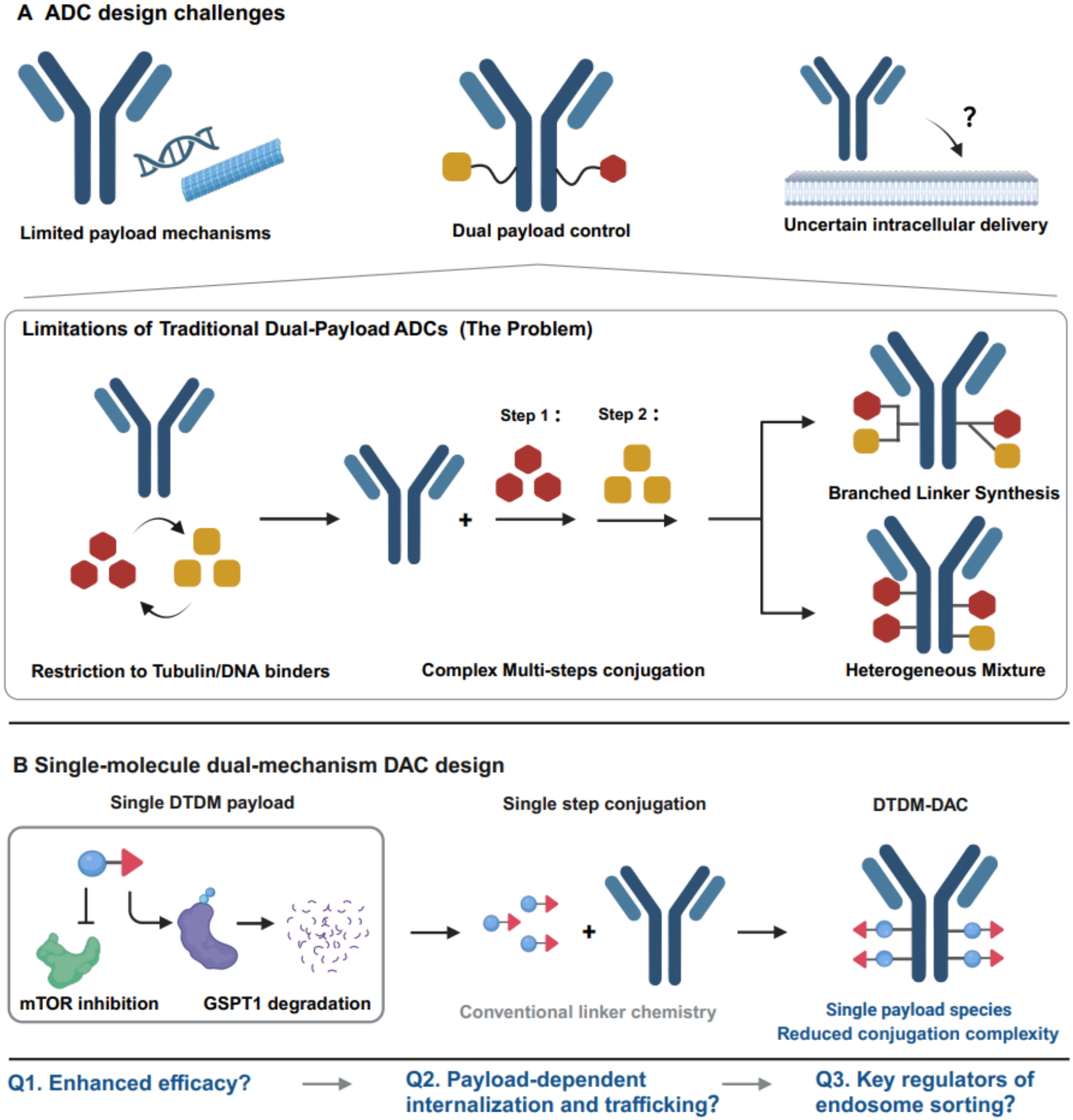
Design concept of single-molecule dual-mechanism degrader–antibody conjugates (DACs). **A**, Design challenges of conventional ADCs and the limitations of dual-payload ADCs. **B,** Design strategy of a single-molecule dual-mechanism DAC based on mTOR inhibition and GSPT1 degradation, and the main research content.

## Results

### Structure optimization of the dual-mechanism payload and construction of HER2-targeted DACs

Starting from the previously reported GSPT1-degradation–mTOR-inhibition dual-mechanism molecule YB-3-17, we carried out structural optimization around the conjugation site required for antibody conjugation^22^. The design retained the structural motif involved in CRBN recognition^31^ while modifying the molecular periphery to install a piperazine group for linker attachment, affording the candidate payloads YN-5-80 and YN-5-290. This design aimed to balance degradation activity, kinase-inhibitory activity and subsequent conjugation compatibility.

We first examined the pharmacological effects of the candidate molecules in T-47D and PC-3 cells. Western blotting showed that both compounds markedly reduced GSPT1 protein levels with a concomitant decrease in p-AKT across 3–300 nM, both changes becoming overall more pronounced with increasing concentration (**Fig. 2A**). Similar protein responses were observed in cells of different tissue origins, indicating that the candidate payloads retained GSPT1 modulation and mTOR-related signaling suppression after the conjugation handle was introduced (Supplementary Fig. 1A). Time-course experiments in PC-3 cells showed significant GSPT1 degradation and mTOR inhibition as early as 2 h (Supplementary Fig. 1B). In in vitro kinase assays at 1 μM, YN-5-80 and YN-5-290 inhibited mTOR by 69.64% and 44.21%, respectively, and YN-5-290 inhibited PI3Kα by 25.32%. Together with the cellular p-AKT results, these data indicate that both molecules retained mTOR-related activity after structural modification (Supplementary Table 11). Single-concentration enzymatic results were used to compare preliminary activities of the candidates and cannot replace full concentration–response curves or directly reflect intracellular target occupancy. Cell-proliferation assays comparing the payloads with single-mechanism molecules and their combination showed that the single-molecule dual-mechanism payload was more active than the combination of the GSPT1 degrader Smol006 and the mTOR inhibitor MLN0128 (Supplementary Fig. 1E).

**Fig. 2.**
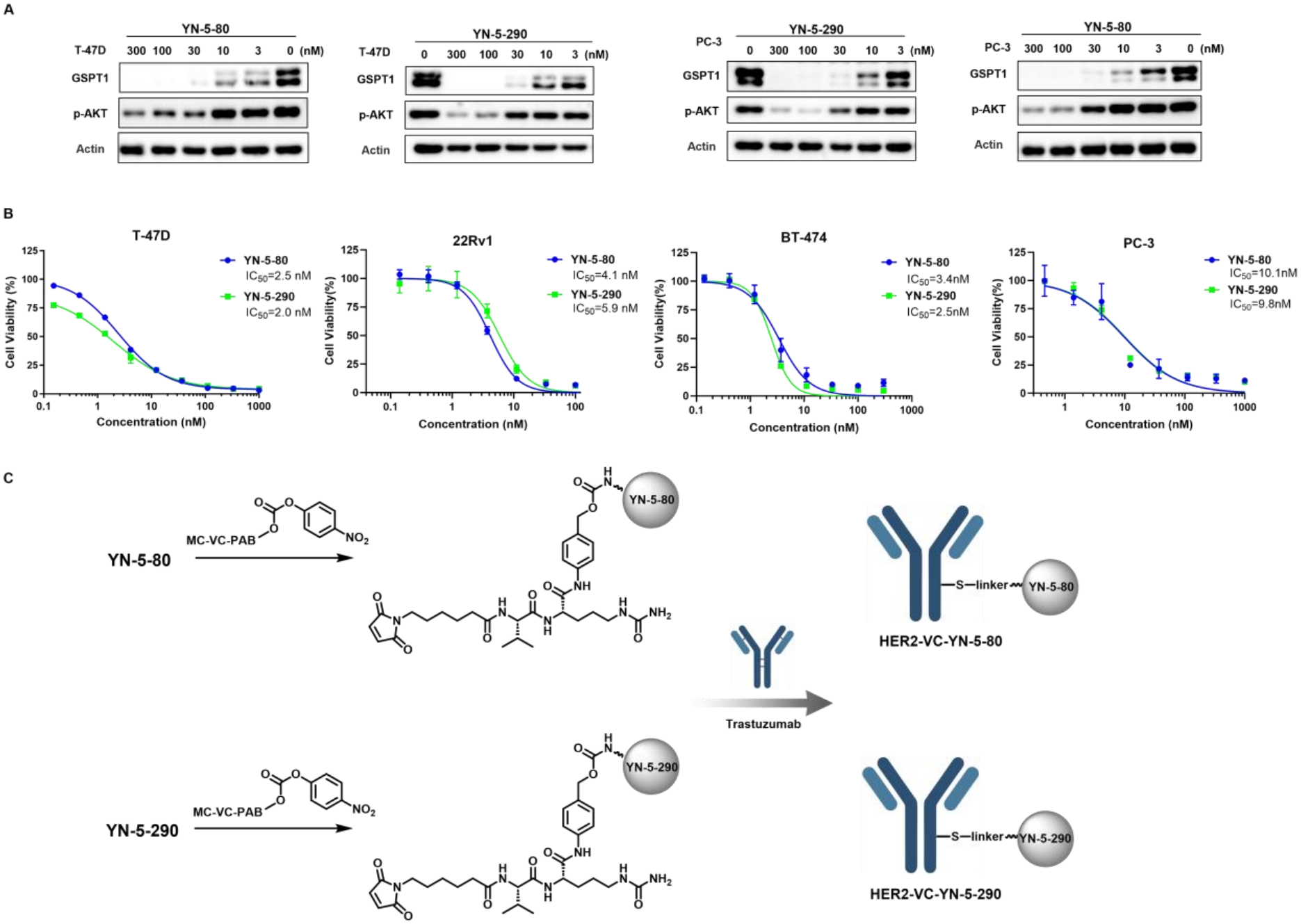
Structure optimization, activity evaluation and construction of HER2-targeted DACs. **A**, Western blot detection of GSPT1 and p-AKT levels in T-47D and PC-3 cells treated with different concentrations of YN-5-80 and YN-5-290 for 16 h; actin served as the loading control. **B,** Anti-proliferative activity of YN-5-80 and YN-5-290 against T-47D, 22Rv1, BT-474 and PC-3 cells (72 h). **C,** Schematic of HER2-targeted DAC construction based on the MC-VC-PABC-PNP linker and trastuzumab.

Cell-proliferation assays further evaluated the overall activity after structural modification. The IC_50_ values of YN-5-80 in T-47D, 22Rv1, BT-474 and PC-3 cells were 2.5, 4.1, 3.4 and 10.1 nM, respectively, and those of YN-5-290 were 2.0, 5.9, 2.5 and 9.8 nM (**Fig. 2B**). Both compounds exhibited nanomolar activity in these models, and good anti-proliferative activity was measured across multiple additional cell lines (Supplementary Fig. 1C, D).

Once molecules combining cellular activity and a conjugatable handle were in hand, we connected the payloads to a linker containing maleimide, valine–citrulline and a para-aminobenzyl unit^32,33^, and conjugated it to partially reduced trastuzumab^16,34^ to generate HER2-targeted conjugates (**Fig. 2C**). Using YN-5-80 and YN-5-290 as payloads, we obtained the DAC580 and DAC290 conjugates, respectively (Supplementary Figs. 2–4).

### DAC activity across HER2-expressing cell lines and potency changes upon conjugation

To evaluate the cellular activity of the dual-mechanism payload after antibody conjugation, we selected tumor cells with different relative HER2 expression levels and compared the anti-proliferative effects of DAC290 (DAR8.0), T-DXd and their respective free payloads YN-5-290 and DXd (**Fig. 3A–F**). BT-474 and NCI-N87 express relatively high HER2 levels, whereas T-47D, PC-3 and Huh-7 express relatively low levels^35–38^. By comparing free payloads with their corresponding conjugates in parallel, we further examined the relationship between the intrinsic activity of a payload and the cellular potency achieved after antibody conjugation.

**Fig. 3.**
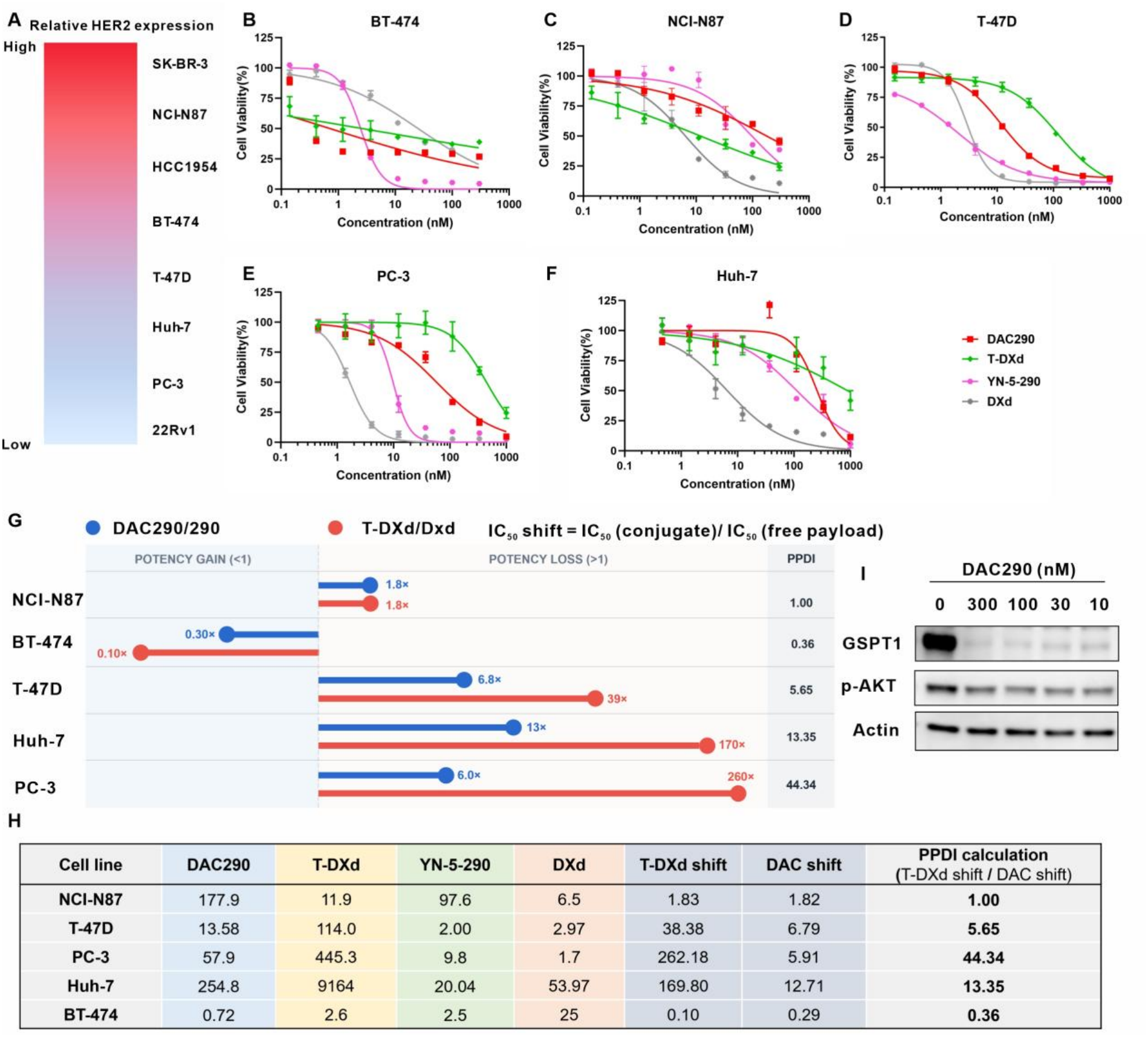
Anti-proliferative activity of the DAC and payload–conjugate potency decoupling in tumor cells with different HER2 expression levels. A, Schematic of relative HER2 expression levels across tumor cell lines. B– F, Anti-proliferative activity (72 h) of DAC290 (DAR8.0), T-DXd and their corresponding free payloads YN-5-290 and DXd in BT-474 (B), NCI-N87 (C), T-47D (D), PC-3 (E) and Huh-7 (F) cells. G, Comparison of the IC_50_ fold-changes of DAC290 (DAR8.0) and T-DXd relative to their respective free payloads. The IC_50_ shift was calculated as the ratio of the IC_50_ of DAC290 (DAR8.0) to that of its corresponding free payload YN-5-290, and of T-DXd to DXd. H, Summary of IC_50_ values of DAC290 (DAR8.0), T-DXd and their corresponding free payloads across cell lines, together with relative potency changes calculated from the IC_50_ ratios above. I, Western blot detection of GSPT1 and p-AKT levels in BT-474 cells treated with different concentrations of DAC290 (DAR8.0) for 16 h; GAPDH served as the loading control.

Given its relatively complete dataset from payload activity evaluation and antibody conjugation through subsequent mechanistic studies, and given the good in vitro antitumor activity of its conjugate, we selected DAC290 (DAR8.0) as the representative construct for presentation in the main text. DAC580 (DAR7.9) was evaluated in parallel under the same experimental conditions; the corresponding results are shown in the Supplementary Information (Supplementary Fig. 5A–F).

DAC290 (DAR8.0) showed anti-proliferative activity in all cell lines tested, but its potency relative to T-DXd was cell-context-dependent. In PC-3 cells, the IC_50_ values of free YN-5-290 and DXd were 9.8 and 1.7 nM, respectively, indicating that the free anti-proliferative activity of YN-5-290 was weaker than that of DXd. After antibody conjugation, the IC_50_ values of DAC290 (DAR8.0) and T-DXd were 57.9 and 445.3 nM, respectively: DAC290 (DAR8.0) was more potent than T-DXd in cells, reversing the potency ranking of the free payloads (**Fig. 3E, H**).

In T-47D cells, the IC_50_ values of YN-5-290 and DXd were 2.00 and 2.97 nM, respectively — the two free payloads were comparably active — whereas the IC_50_ values of DAC290 (DAR8.0) and T-DXd were 13.58 and 114.0 nM, and DAC290 (DAR8.0) again showed stronger anti-proliferative activity (**Fig. 3D, H**). In Huh-7 cells, the concentration–response curves of the two conjugates also differed (**Fig. 3F**). These results indicate that DAC290 (DAR8.0) retains substantial cellular activity in several HER2-mid/low-expressing cells, and that the relative potency after conjugation cannot be inferred directly from the activity ranking of the free payloads.

The advantage of DAC290 (DAR8.0) over T-DXd was not observed in every cell line, however. In NCI-N87 cells, the IC_50_ values of free YN-5-290 and DXd were 97.6 and 6.5 nM, and the corresponding conjugates DAC290 (DAR8.0) and T-DXd showed IC_50_ values of 177.9 and 11.9 nM, respectively (**Fig. 3C, H**); in this model, DXd and T-DXd were more anti-proliferative than YN-5-290 and DAC290 (DAR8.0). Compared with the PC-3 and T-47D results, the relative potency between different conjugates was affected by cell context.

To compare the apparent potency changes of the two payloads before and after antibody conjugation, we divided the IC_50_ of each conjugate by that of its corresponding free payload to obtain the IC_50_ shift upon conjugation. We then divided the T-DXd/DXd shift by the DAC290 (DAR8.0)/YN-5-290 shift to define the payload–conjugate potency decoupling index (PPDI). A PPDI greater than 1 indicates that, relative to their respective free payloads, DAC290 (DAR8.0) retains a greater fraction of apparent potency after conjugation than T-DXd. In PC-3 cells, the IC_50_ of DAC290 (DAR8.0) increased ∼5.9-fold relative to YN-5-290, whereas that of T-DXd increased ∼262-fold relative to DXd; in T-47D cells, the corresponding changes were ∼6.79-fold and ∼38.4-fold. The ratios of these fold-changes were 44.34 and 5.65 in PC-3 and T-47D cells, respectively, whereas in NCI-N87 cells the ratio was close to 1 (**Fig. 3G, H**). These results further demonstrate that the relative potency changes of different payloads after antibody conjugation are not uniform and are cell-context-dependent.

Western blotting was performed to examine pharmacodynamic changes after DAC treatment. DAC580 (DAR7.9) and DAC290 (DAR8.0) reduced both GSPT1 and p-AKT levels in BT-474 cells (**Fig. 3I**). Together with the free-payload activity data, these results show that the DACs retained pharmacodynamic signatures consistent with GSPT1 degradation and mTOR-related signaling suppression after antibody conjugation.

### Enhanced internalization and conjugation-dependent HER2 downregulation of dual-mechanism DACs

To investigate whether the decoupling of payload and conjugate activity relates to post-conjugation cellular behavior, we first compared binding of the different conjugates to recombinant human HER2 protein. ELISA showed apparent EC_50_ values of 7.954, 11.91, 43.02 and 70.02 ng/mL for the HER2 antibody, T-DXd, DAC290 (DAR8.0) and DAC580 (DAR7.9), respectively (**Fig. 4A**). The binding curves of both DACs were right-shifted relative to the HER2 antibody and T-DXd, indicating reduced apparent HER2-binding signal in this assay. We next compared internalization-related behavior of the different antibodies and conjugates. In T-47D cells, after 2 h of treatment, DAC290 (DAR3.5) and DAC580 (DAR4.4) produced higher fluorescence signals than the HER2 antibody and T-DXd (**Fig. 4B**). In parallel, using higher-DAR batches, AF488-labeling experiments similarly showed that, compared with the HER2 antibody and T-DXd treatment groups, more cell-associated fluorescent puncta were observed after DAC290 (DAR8.0) and DAC580 (DAR7.9) treatment, and quantification normalized to nucleus number further supported this observation (**Fig. 4C, D**). Thus, although the HER2-binding curves of both DACs were right-shifted, their intracellular internalization-associated signals were not correspondingly reduced. Live-cell imaging further showed that the red-fluorescence signals of DAC290 (DAR8.0) and of the GSPT1-degradation-inactivated control DAC290-ET accumulated over time and were overall higher than those of the HER2 antibody and T-DXd (**Fig. 4E**). Notably, DAC290 (DAR8.0) also increased T-DXd-associated cellular fluorescence (Supplementary Fig. 8A). DAC290-ET retained strong cell-associated fluorescence, indicating that this construct preserved internalization-associated behavior.

**Fig. 4.**
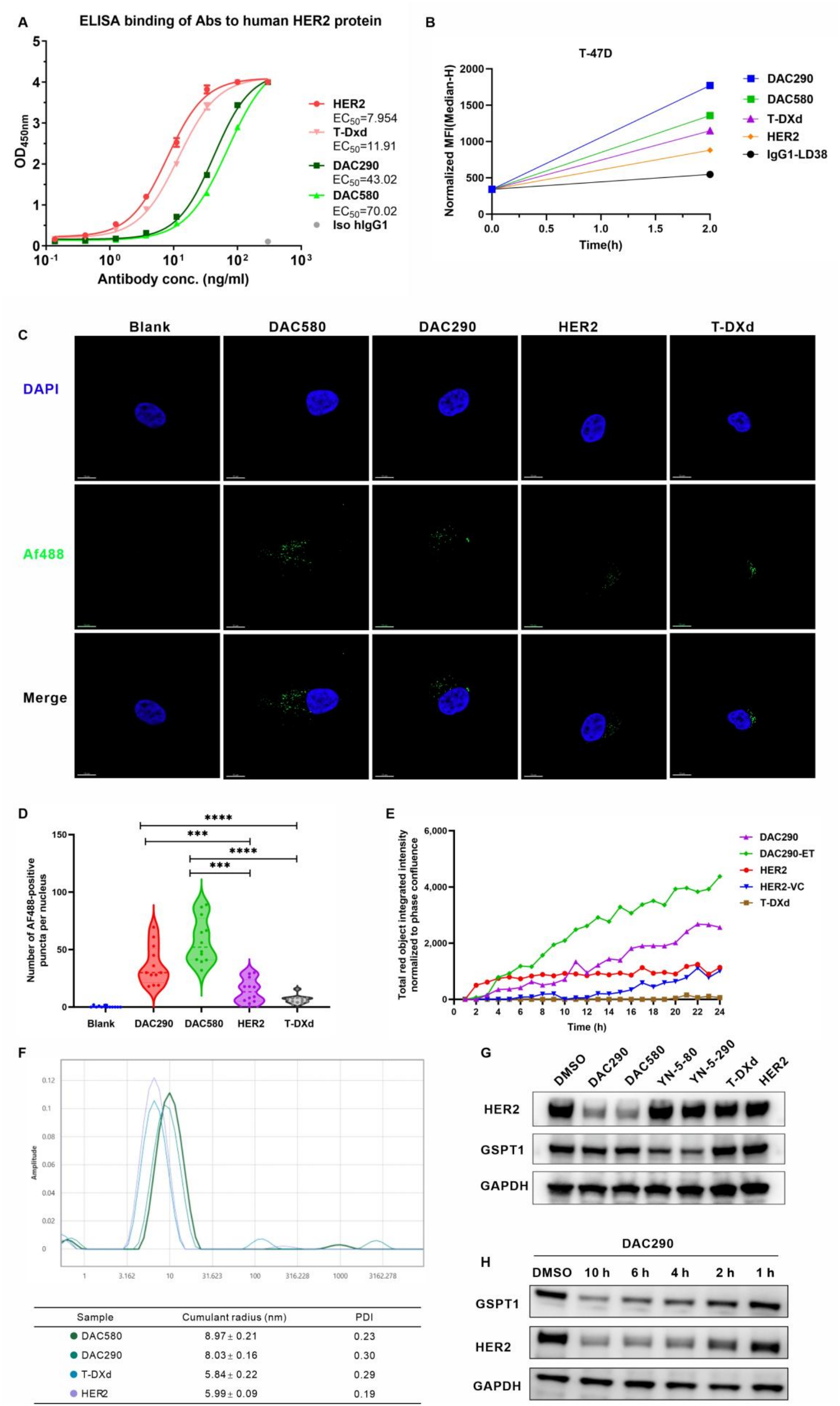
HER2-binding properties, cellular uptake and physicochemical characterization of the DACs. **A**, ELISA detection of binding of the HER2 antibody, T-DXd, DAC290 (DAR8.0) and DAC580 (DAR7.9) to human HER2 protein; human isotype IgG1 (Iso hIgG1) served as the negative control. **B,** Fluorescence-signal changes of different antibodies and conjugates in T-47D cells (0–2 h, DAC580 (DAR4.4) and DAC290 (DAR3.5)). **C,** Representative fluorescence images of PC-3 cells treated with AF488-labeled antibodies and conjugates (100 nM, DAC290 (DAR8.0) and DAC580 (DAR7.9)) for 6 h; DAPI (blue), AF488 (green). **D,** Quantification of AF488-positive fluorescent puncta per nucleus in **C**. **E,** Incucyte live-cell imaging of red-fluorescence accumulation of different antibodies and conjugates (0–24 h, DAC290(DAR8.0)), normalized to cell confluence. **F,** Hydrodynamic radius and polydispersity index (PDI) of the HER2 antibody, T-DXd, DAC290 (DAR8.0) and DAC580 (DAR7.9) measured by dynamic light scattering (DLS); hydrodynamic radius is shown as mean ± s.d. **G,** Western blot detection of HER2 and GSPT1 protein levels in 293T cells treated with different compounds (DAC290 (DAR8.0) and DAC580 (DAR7.9)); GAPDH served as the loading control. **H,** Western blot detection of HER2 and GSPT1 protein changes in PC-3 cells treated with 100 nM DAC290 (DAR8.0) for the indicated times (1, 2, 4, 6 and 10 h); GAPDH served as the loading control.

To examine whether payload conjugation was accompanied by changes in the physicochemical properties of the conjugates, we measured hydrodynamic radius by dynamic light scattering (DLS). The hydrodynamic radii of DAC580 (DAR7.9) and DAC290 (DAR8.0) were 8.97 ± 0.21 nm and 8.03 ± 0.16 nm, respectively — both higher than those of the HER2 antibody (5.99 ± 0.09 nm) and T-DXd (5.84 ± 0.22 nm) (**Fig. 4F**). Together with the HER2-binding and fluorescence-imaging results, these data show that payload conjugation altered not only the hydrodynamic properties of the DACs but also cell-associated fluorescent behavior, indicating that their cellular behavior cannot be predicted from HER2-binding signal alone.

Given the enhanced internalization-associated signals of the DACs, we next examined HER2 receptor changes after treatment. In 293T cells, DAC580 (DAR7.9) and DAC290 (DAR8.0) treatment reduced HER2 protein levels, whereas free YN-5-80, YN-5-290, the HER2 antibody and T-DXd did not cause comparable HER2 decreases (**Fig. 4G**). In PC-3 cells, treatment with 100 nM DAC290 (DAR8.0) or DAC580 (DAR7.9) led to time-dependent decreases in both HER2 and GSPT1 protein levels (**Fig. 4H** and Supplementary Fig. 8B), suggesting that the HER2 decrease was independent of payload activity. These results demonstrate that the DAC-mediated promotion of HER2 internalization and degradation is conjugation-state-dependent — neither the bare antibody nor free payloads could reproduce it — and therefore constitutes a direct functional readout of conjugation state reshaping receptor fate.

To further dissect the contributions of the antibody, the payload and the intact conjugate, we compared the active DACs, the ET controls, the HER2 antibody, T-DXd, T-DM1 and free payloads in Huh-7 cells. DAC580 (DAR7.9) and DAC290 (DAR8.0) at 30 and 100 nM were accompanied by decreases in both HER2 and GSPT1 proteins; the free payloads reduced GSPT1 levels but did not cause comparable HER2 decreases. Under the same conditions, neither DAC580-ET (HER2-YN-5-80-ET-DAR6.3) nor DAC290-ET (HER2-YN-5-290-ET-DAR6.3) reproduced the pronounced HER2 and GSPT1 decreases induced by the active DACs (Supplementary Figs. 6 and 7). Combined with the strong cell-associated fluorescence retained by DAC290-ET, these parallel control experiments show that cell-associated fluorescent accumulation and subsequent protein-level changes are not fully concordant — the latter depends on the functional state of the payload. To probe the cellular processes involved in these protein changes, we applied pharmacological interventions with MG132, MLN4924 and chloroquine in PC-3 cells. HER2 and GSPT1 levels after DAC treatment varied under different intervention conditions (Supplementary Fig. 8C), suggesting that the decreases of the two proteins may involve distinct cellular degradation processes.

### μMap proximity labeling and gene knockdown identify DAC-associated trafficking candidates

To probe the molecular basis of DAC internalization and HER2 downregulation, we combined μMap proximity labeling with mass-spectrometry analysis to screen candidate DAC-associated proteins. First, we further conjugated an iridium photocatalyst onto the antibody component of DAC290 (DAR8.0) and DAC580 (DAR7.9) to generate the μMap probes Ir-DAC290 and Ir-DAC580, respectively (Supplementary Fig. 9B–E). Western blotting and CCK-8 assays showed that Ir-DAC290 retained HER2- and GSPT1-modulating activity while maintaining cellular anti-proliferative activity comparable to DAC290 (Supplementary Fig. 9F, G). The probes were then incubated with Huh-7 cells; with a diazirine–biotin probe present, 450-nm illumination labeled proximal proteins, which were enriched with streptavidin and identified by LC–MS/MS (**Fig. 5A**). This strategy, based on photocatalytic proximity labeling, captures proteins in spatial proximity within the cellular environment and resolves the local protein network of a given molecule by mass spectrometry^8,29^. Using the HER2 antibody, T-DXd and IgG as controls, we compared the proximity-protein enrichment of Ir-DAC290 and Ir-DAC580 at 2 and 6 h.

**Fig. 5.**
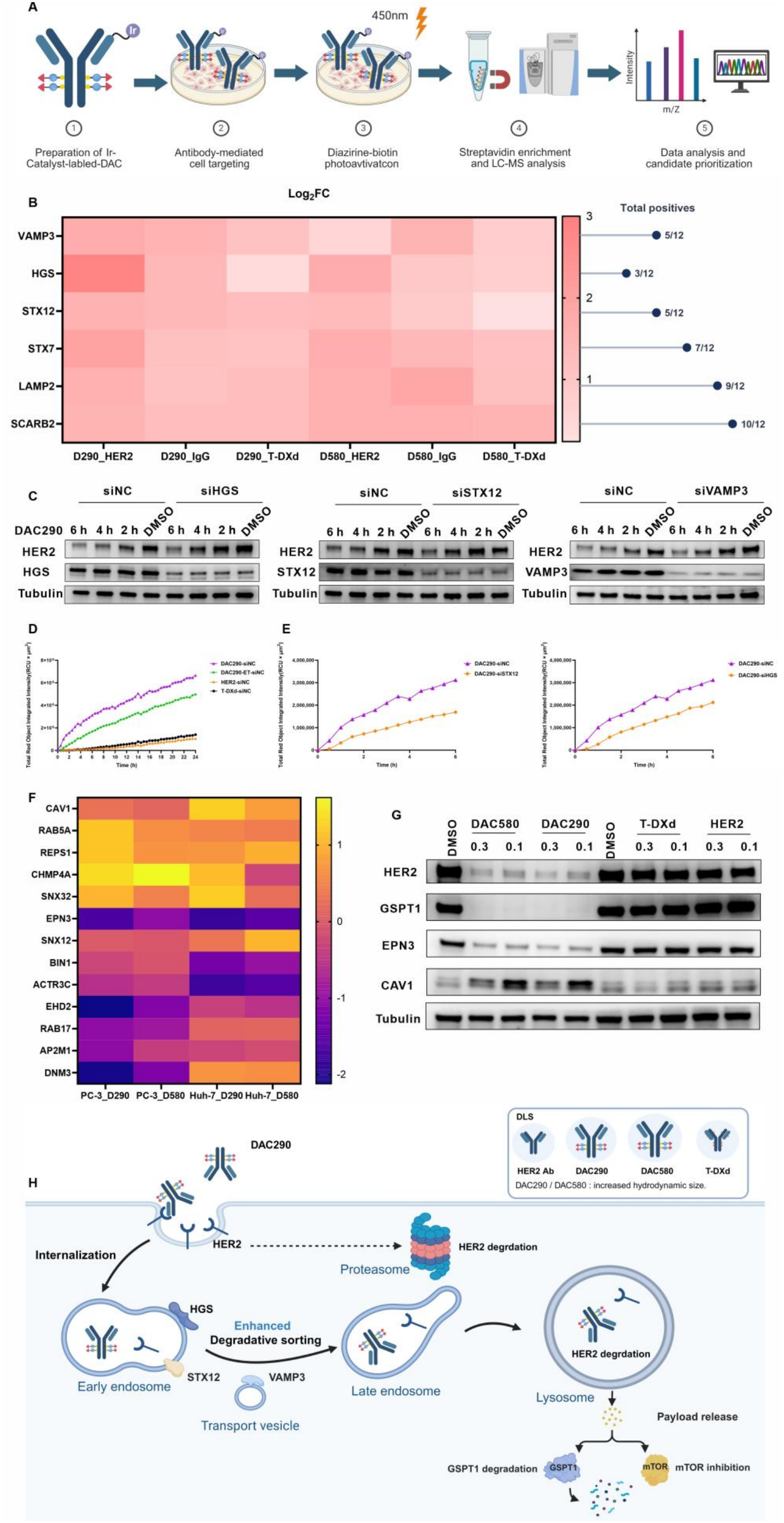
μMap- and RNA-seq-guided screening of endocytosis-related proteins and investigation of DAC intracellular trafficking. **A**, Workflow of DAC proximity-proteomics analysis based on photocatalytic proximity labeling (μMap). **B,** Enrichment heat map of the six candidate proteins obtained by μMap screening and statistics of significant-enrichment frequencies. **C,** Western blot detection of HER2 protein levels after DAC290 (DAR8.0) treatment for the indicated times (2, 4 and 6 h) following individual knockdown of HGS, STX12 or VAMP3; tubulin served as the loading control. **D,** Dynamic monitoring of cell-associated red-fluorescence signals of DAC290 (DAR8.0), DAC290-ET, the HER2 antibody and T-DXd (0–24 h). **E,** Dynamic monitoring of cell-associated red-fluorescence signals of DAC290 (DAR8.0) (0–6 h) after knockdown of STX12 (left) or HGS (right). **F,** Expression heat map of endocytosis- and intracellular-trafficking-related genes in PC-3 and Huh-7 cells treated with DAC290 (DAR8.0) or DAC580 (DAR7.9). **G,** Western blot detection of HER2, GSPT1, EPN3 and CAV1 protein levels in Huh-7 cells after treatment with different agents for 12 h. **H,** Schematic model of DAC-mediated HER2 intracellular trafficking, receptor degradation and dual-mechanism payload action.

Among the DAC-associated candidates were endosomal- or lysosomal-trafficking-related proteins including HGS, STX12, VAMP3, STX7, LAMP2 and SCARB2^39–43^ (**Fig. 5B**). In a recent study, the MacMillan group used time-resolved μMap to dissect trastuzumab-induced HER2 internalization and found that the HER2-associated proximity-protein profile changes dynamically over time — early profiles are dominated by membrane-associated proteins, whereas later stages feature more lysosomal-trafficking- and proteolysis-related proteins^8^. Consistent with this, we observed distinct enrichment patterns of DAC-associated candidates at different treatment times. HGS reached significant enrichment in three of six comparisons at 2 h but not at 6 h; STX12 was enriched in three comparisons at 2 h and two at 6 h; and VAMP3 was enriched in two and three comparisons, respectively (data in detail in Supplementary Fig. 10A, B). STX7, LAMP2 and SCARB2 were also detected in multiple comparisons. These results show that the proximity-protein profiles of the DACs are time- and control-dependent, providing candidates for functional validation.

We then knocked down HGS, STX12 and VAMP3 to examine their effects on DAC290 (DAR8.0)-induced HER2 changes. In Huh-7 cells, after individual knockdown of these proteins, HER2 levels were compared at different times after DAC290 (DAR8.0) treatment, using each untreated group as its own baseline. Compared with the negative siRNA group, knockdown of HGS, STX12 or VAMP3 altered the magnitude or time course of the HER2 decrease (**Fig. 5C**), indicating that these proteins participate in DAC290 (DAR8.0)-associated HER2 processing. Functionally, HGS-mediated endosomal sorting, together with the vesicular trafficking and membrane fusion involving STX12 and VAMP3, may jointly influence the entry of HER2 into subsequent intracellular trafficking and degradation pathways. These results suggest that DAC290 (DAR8.0)-induced HER2 downregulation may depend on specific endosomal-sorting and vesicle-trafficking steps rather than on receptor internalization or lysosomal degradation capacity alone. Further assays showed that VAMP3 knockdown also slowed the DAC290 (DAR8.0)-induced GSPT1 decrease (Supplementary Fig. 10C), indicating that perturbing endosomal-trafficking proteins affects not only DAC-associated HER2 changes but also intracellular payload delivery and its target response.

We further used live-cell fluorescence imaging to examine DAC-associated cellular fluorescence after candidate knockdown. Under negative-siRNA conditions, the red-fluorescence signals of DAC290 (DAR8.0) and of the GSPT1-degradation-inactivated control DAC290-ET accumulated gradually over time and were overall higher than those of the HER2 antibody and T-DXd (**Fig. 5D**). DAC290-ET retained strong cell-associated fluorescence, indicating that inactivation of its GSPT1-degradation activity did not abolish its cell-associated behavior. Furthermore, knockdown of STX12 or HGS reduced the red-fluorescence accumulation of the DAC290 (DAR8.0) treatment group within the first 6 h relative to the corresponding negative-siRNA group (**Fig. 5E**). Together with the HER2 protein-level changes, these results suggest that STX12 and HGS may participate in DAC-associated intracellular trafficking and receptor processing. Notably, knockdown of HGS or STX12 affected both HER2 protein changes and DAC-associated cellular fluorescence, indicating that both may be involved in early intracellular processing of the DAC and related to HER2 trafficking and payload delivery. Previous studies have shown that HER2–antibody complexes can enter early endosomes via internalization and be sorted between receptor recycling and lysosomal degradation, and that different antibody formats can influence HER2 trafficking and ultimate fate^26^. Our results further suggest that HGS- and STX12-related trafficking processes may participate in the early intracellular processing of DAC290.

We further examined the functions of other candidate proteins. Knockdown of LAMP2, STX7 or SCARB2 did not noticeably attenuate the DAC290 (DAR8.0)-induced decreases in HER2 and GSPT1 proteins (Supplementary Fig. 10D–F). Compared with the endosomal sorting and vesicular trafficking processes involving HGS, STX12 and VAMP3, these proteins are more engaged in late-endosome maturation, lysosomal function maintenance and terminal membrane fusion^44–46^. These results suggest that, although multiple endosomal–lysosomal-related proteins can be detected by μMap under DAC treatment, their functional contributions to DAC290 (DAR8.0)-induced HER2 downregulation may differ. The specific endosomal-sorting and vesicle-trafficking steps involving HGS, STX12 and VAMP3 may play more direct roles, whereas LAMP2-, STX7- and SCARB2-related^47–48^ late degradation processes showed no obvious functional impact under our experimental conditions.

On the other hand, perturbation of the candidate E3 ubiquitin ligase TRIM3^49^ did not produce clear HER2 recovery either (Supplementary Fig. 10G). A recent study from the MacMillan group found that WWP2 participates in HER2 homeostasis and receptor degradation after trastuzumab treatment, further indicating that HER2 ubiquitination may be E3-ligase-dependent and cell-context-dependent^8^. If ubiquitination contributes to DAC-induced HER2 downregulation, the process may involve the concerted action of multiple E3 ligases or other ubiquitination regulators with functional redundancy, such that perturbing a single protein yields no obvious effect.

To further analyze cellular states after DAC treatment, we compared the transcriptomes of PC-3 and Huh-7 cells treated with DAC290 (DAR8.0), DAC580 (DAR7.9) or T-DXd. Differential-expression analysis revealed changes in endocytosis- and intracellular-trafficking-related genes after treatment with both DACs, although the alteration patterns varied with cell context and construct (**Fig. 5F** and Supplementary Fig. 11). For example, in PC-3 cells, genes such as *RAB5A*, *SNX32* and *REPS1* were upregulated in the DAC290 (DAR8.0) group relative to the T-DXd group; in Huh-7 cells, *CAV1*, *EPN3* and related genes showed distinct expression changes. RAB5A is an important regulator of early-endosome formation and trafficking, SNX32 participates in the recognition, sorting and recycling of endosomal cargo proteins, EPN3 belongs to the epsin endocytic-adaptor family, and CAV1 is a major component of caveolae structures and related membrane-trafficking processes^50–52^.

We next examined several candidate proteins in Huh-7 cells. Western blotting showed that DAC580 (DAR7.9) and DAC290 (DAR8.0) treatment decreased EPN3 protein levels and increased CAV1 protein levels, accompanied by decreases in HER2 and GSPT1; the HER2 antibody and T-DXd controls did not show the same protein-change pattern (**Fig. 5G**). These results indicate that the expression states of endocytosis- and intracellular-trafficking-related molecules change after DAC treatment. Beyond endocytosis- and trafficking-related genes, we performed pathway-enrichment analysis on the transcriptome data to examine payload-mechanism-related molecular responses after DAC treatment. The results showed additional changes in pathways related to protein-synthesis regulation, mTOR signaling and cellular stress; detailed results are presented in the Supplementary Information (Supplementary Fig. 11).

### In vivo antitumor activity of DACs in tumor models with different HER2 expression levels

To evaluate the in vivo antitumor activity of the dual-mechanism DACs, we established xenograft models derived from BT-474, NCI-N87 and Huh-7 cells and examined the efficacy of different DAC constructs across HER2-expression backgrounds.

First, in the BT-474 xenograft model with relatively high HER2 expression, mice were treated with DAC580 (DAR4.4) and DAC290 (DAR3.5) at 3 and 10 mg/kg, with T-DXd at 3 mg/kg and a vehicle group as controls (lower-DAR batches were intentionally selected for this highly sensitive model to better evaluate the dose-dependent efficacy and avoid maximal response masking). Tumor volumes in the vehicle group increased continuously over the observation period, whereas tumor growth was inhibited in both DAC treatment groups (**Fig. 6A**). Mean tumor volumes in the 3 mg/kg groups remained low throughout the observation period; mean tumor volumes in the 10 mg/kg groups shrank further after dosing and then remained low (T-DXd was administered a second time on day 13). These results indicate that DACs built with both dual-mechanism payloads can suppress BT-474 xenograft growth. Body weight was monitored in parallel during dosing and remained generally stable in all DAC treatment groups, with no sustained decline over the observation period (Supplementary Fig. 12C). Together with the tumor-growth curves, these data demonstrate in vivo antitumor activity of both DACs in this model.

**Fig. 6.**
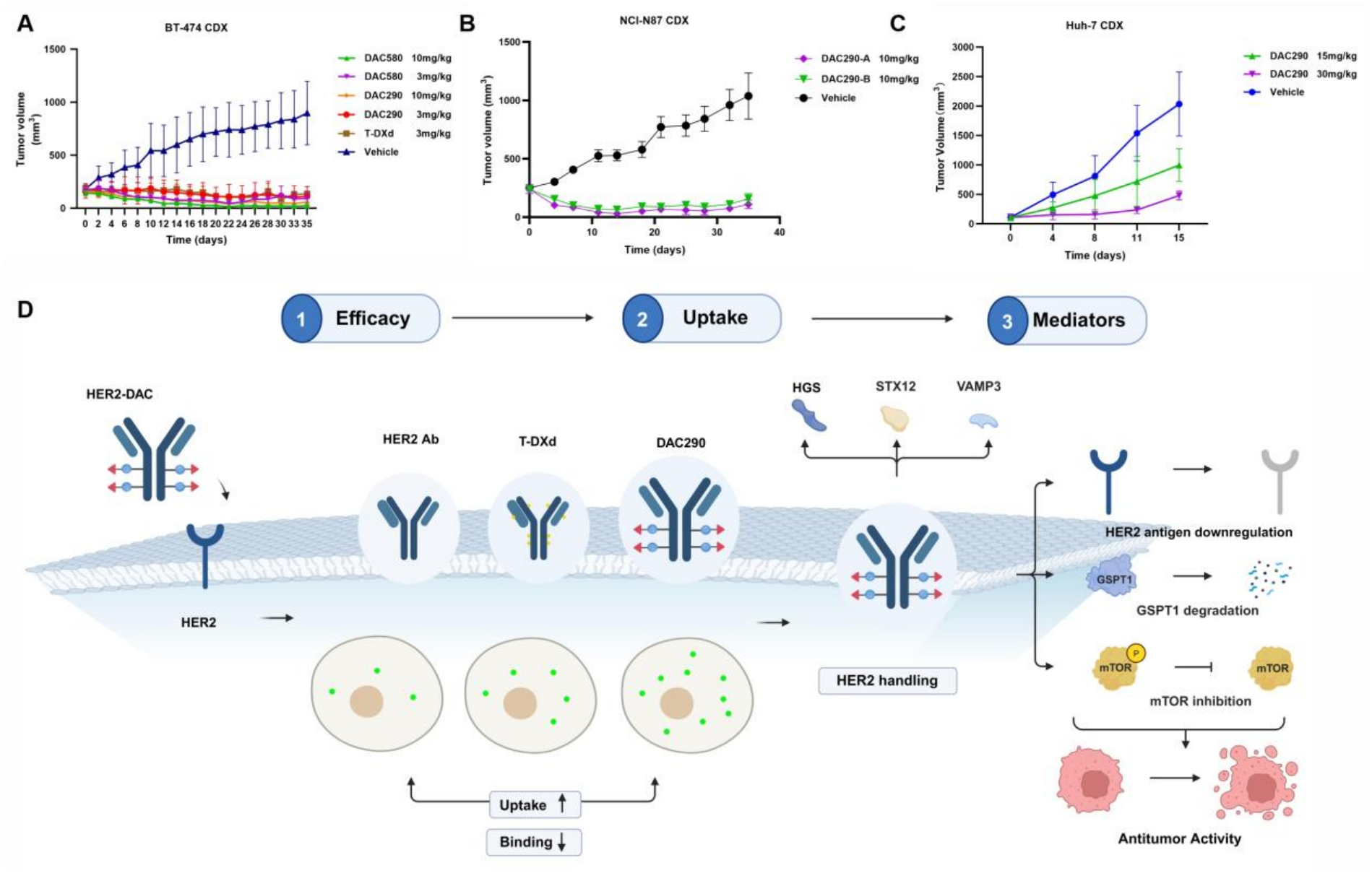
In vivo antitumor activity of HER2-targeted DACs and the potential mechanism of action. **A**, Tumor-growth curves in the BT-474 cell line-derived xenograft (CDX) model after a single administration of DAC580 (DAR4.4) (3 and 10 mg/kg) or DAC290 (DAR3.5) (3 and 10 mg/kg); T-DXd (3 mg/kg) administered on day 1 with a second dose on day 13. **B**, Tumor-growth curves in the NCI-N87 CDX model after a single administration of DAC290-A and DAC290-B (both at 10 mg/kg). **C**, Tumor-growth curves in the Huh-7 CDX model treated with DAC290 (DAR8.0) (15 and 30 mg/kg), administered twice weekly. **D**, Integrated model schematic of DAC cellular uptake, HER2 receptor processing, and the dual-mechanism pharmacological actions of GSPT1 degradation and mTOR inhibition.

To examine the effects of DAC290 in different tumor models, we further compared two DAC290 constructs, DAC290-A and DAC290-B, in the NCI-N87 gastric-cancer xenograft model. Compared with the vehicle group, both constructs reduced mean tumor volume at 10 mg/kg and delayed subsequent tumor growth (**Fig. 6B**). Mean tumor volumes in both groups remained low over an extended observation period after dosing, with varying degrees of regrowth at later stages. These results indicate that the DAC290 series exerts tumor-suppressive effects that persist for a certain period in the NCI-N87 model.

Given that in vitro experiments showed DAC290 retained anti-proliferative activity in some HER2-mid/low-expressing cells, we further evaluated its in vivo efficacy in the Huh-7 xenograft model. Compared with the vehicle group, both the 15 and 30 mg/kg groups of DAC290 (DAR8.0) (administered twice weekly) showed slower tumor growth; at the end of the observation period, mean tumor volume in the 30 mg/kg group was lower than that in the 15 mg/kg group (**Fig. 6C**). These results indicate that DAC290 (DAR8.0) retains in vivo antitumor activity in the Huh-7 model, with differing degrees of tumor suppression between the two dose groups.

## Discussion

Starting from our previously developed dual-mechanism molecule YB-3-17, we introduced a conjugatable handle by structural optimization, obtained a payload combining GSPT1-degradation and mTOR-inhibition activities, and constructed HER2-targeted DACs. Whereas existing dual-payload ADCs typically deliver multiple pharmacological actions by installing two small molecules separately on the same antibody^22^, this study integrates the two activities into a single payload molecule, providing an alternative design for multi-mechanism antibody conjugates. The payload retained the relevant cellular activities after structural modification, and the resulting DACs induced GSPT1 decreases and suppressed mTOR-related signaling, supporting the feasibility of this design strategy.

Beyond payload-mediated GSPT1 degradation, DAC treatment was accompanied by HER2 protein decreases. Free payloads lowered GSPT1 but did not cause comparable HER2 changes, and neither the HER2 antibody nor control ADCs reproduced the dual-protein decrease induced by active DACs. These findings suggest that the conjugate formed by the antibody and payload may possess receptor-regulation features distinct from the individual components. The two sets of effects should be distinguished: GSPT1 degradation and mTOR inhibition are the designed functions of the payload, whereas HER2 downregulation is a receptor phenotype observed after DAC treatment whose precise execution remains to be defined. Notably, WWP2-mediated trastuzumab-induced HER2 degradation is a slow process (∼80% reduction over 24 h), whereas the DAC-induced HER2 downregulation observed here occurred earlier and preceded the GSPT1 decrease, suggesting that it is unlikely to be a simple replay of the canonical WWP2-dependent degradation program and more likely involves early endosomal sorting reshaped by the conjugation state^8^. From a translational perspective, a DAC that delivers a differentiated payload mechanism while actively clearing HER2 itself holds particular value for patients whose tumors retain HER2 but have developed cross-resistance to TOP1-inhibitor payloads.

We also observed a reversal of the relative potency ranking between free payloads and conjugates. In PC-3 cells, free YN-5-290 was less active than DXd, whereas DAC290 was more active than T-DXd; in T-47D cells, the two free payloads were similarly active but the potency gap between the conjugates widened markedly. Conversely, in NCI-N87 cells, T-DXd was more active than DAC290. These results show that the cellular activity of a free payload does not fully predict potency after antibody conjugation, and that a cell-context-dependent potency decoupling exists between payload and conjugate.

This decoupling may arise from the different routes by which the two classes of molecules reach intracellular targets. The apparent activity of a free payload is influenced by membrane permeability and target sensitivity; an antibody conjugate must additionally undergo antigen binding, internalization, intracellular sorting, linker processing and payload translocation^53^. The IC_50_ shift upon conjugation therefore reflects the combined action of multiple factors and cannot be equated directly with delivery efficiency. When optimizing payloads, cellular behavior and intracellular target responses of the conjugate should be evaluated alongside comparisons of free-molecule activity.

The HER2-binding and internalization assays of the DACs offer clues for understanding these differences. The HER2-binding curves of DAC290 and DAC580 were right-shifted relative to the bare antibody, yet their internalization-associated fluorescence signals were enhanced and their hydrodynamic radii increased. Previous studies have shown that drug conjugation and receptor engagement can affect antibody internalization or intracellular distribution^54^. The physicochemical changes observed here may contribute to modulating DAC cellular behavior, although a direct causal link between the size change and enhanced internalization remains to be verified. Notably, DAC290-ET retained strong internalization-associated fluorescence but did not reproduce the pronounced HER2 and GSPT1 decreases caused by active DACs, indicating that enhanced internalization-associated signals and subsequent protein responses are not fully concordant.

μMap proximity labeling and functional perturbation further focused the investigation on endosomal trafficking. HGS, a component of the ESCRT-0 complex, participates in the recognition and sorting of ubiquitinated membrane cargo^55^; STX12 and VAMP3 are involved in endosomal membrane trafficking^42^. In this study, knockdown of HGS, STX12 or VAMP3 affected the DAC290-induced HER2 changes, and VAMP3 knockdown also affected the GSPT1 decrease. RNA-seq and protein assays further showed changes in trafficking-related molecules such as EPN3 and CAV1. Because these expression changes may include post-treatment cellular feedback, their relationship to early DAC internalization remains to be clarified.

Integrating these results, we propose a working model of DAC intracellular action (**Fig. 6D**): payload conjugation is accompanied by changes in the physicochemical properties and internalization-related behavior of the conjugate; after the DAC binds HER2 and enters the cell, endosomal-trafficking proteins participate in receptor processing and influence the intracellular pharmacological action of the payload. This model provides directions for connecting receptor changes to DAC activity, but the specific molecules responsible for HER2 ubiquitination remain unidentified, changes in receptor recycling versus degradative sorting await direct verification, and a systematic comparison of our μMap enrichment list with published HER2 proximity-interactome resources^8^ would help distinguish DAC-specific recruited processing machinery from constitutive HER2 interactors.

In vivo, the DACs showed antitumor activity in the BT-474, NCI-N87 and Huh-7 xenograft models, indicating that this strategy warrants further evaluation across HER2-expression backgrounds. However, the in vitro potency advantage of DAC290 over T-DXd observed in some cell lines cannot be extrapolated directly to the in vivo setting; matched constructs, receptor-recovery assays and intracellular payload quantification should be combined to further define the relationship among conjugate properties, intracellular trafficking and efficacy, and pharmacokinetic and systemic-toxicity evaluations should be performed to assess translational potential.

In summary, by integrating two complementary pharmacological activities — GSPT1 molecular-glue degradation and mTOR inhibition — into a single conjugatable chemical entity, this study constructed the HER2-targeted DAC290 and demonstrated the feasibility of delivering an SMDM payload synchronously through a single linker and a single internalization event — a key step for DACs from one antibody delivering one degradation mechanism toward one payload carrying a combination of mechanisms.

More importantly, this study reveals that a conjugate is not a simple superposition of antibody, linker and payload. While retaining dual-mechanism pharmacological output, YN-5-290 displayed a conjugation-state-dependent receptor-processing phenotype — increased hydrodynamic radius, enhanced internalization signals and early HER2 downregulation (stronger than trastuzumab and T-DXd under matched conditions); a matched control bearing an inactivated GSPT1-degradation handle but retaining strong internalization (DAC290-ET) cleanly separated this phenotype from payload pharmacology, demonstrating that the conjugation state itself constitutes a regulatory variable that had not been systematically appreciated. On this basis, the cell-context-dependent potency decoupling revealed by the conjugate/free-payload IC_50_ fold-change metric — DACs whose free activity was weaker than DXd outperforming T-DXd in several HER2-mid/low-expressing cells — is no longer an anomaly but a direct manifestation of this regulatory variable: conjugate potency depends on how smoothly payload pharmacology hands off to intracellular fate, not simply on how potent the free payload is.

Mechanistically, to our knowledge, this is the first study to perform μMap proximity proteomics with a DAC probe retaining full pharmacological activity, identifying and functionally validating endosomal-processing nodes — including HGS, STX12 and VAMP3 — that jointly shape receptor fate and payload pharmacological output, integrating receptor processing and payload effect from two parallel processes into a single experimentally testable functional-coupling pathway. The significant antitumor activity of YN-5-290 in HER2-high- and HER2-low-expressing xenograft models suggests that this coupling carries translational therapeutic value.

Taken together, this study answers the three questions posed in the Introduction and proposes an ADC optimization framework of co-designing payload pharmacology with intracellular delivery: evaluating a payload should ask not only what it does but also how it is handled by the cell. SMDM payloads and active DAC probes provide the chemical entity and methodological entry point, respectively, offering a new conceptual basis and experimental path for overcoming the bottlenecks of concentrated payload mechanisms and convergent resistance pressures in current ADCs. This work nonetheless has boundaries: the conjugation-state-dependent phenotypes and functional coupling have been characterized mainly in HER2 models, and the generalizability of the SMDM strategy to other antigen–antibody combinations and degradation targets, as well as the in vivo pharmacokinetics and resistance evolution of dual-mechanism payloads, remain to be tested. Future work will proceed along two directions: extending the co-design framework to more receptor–payload combinations, and dissecting the determinants of DAC intracellular processing around nodes such as HGS, STX12 and VAMP3, moving the framework from proof of concept toward predictive design principles.

## Acknowledgements

This work was supported by the National Natural Science Foundation of China (Nos. 82125034, 82330115), the National Key R&D Program of China (Nos. 2021YFA1300200, 2021YFA1302100), the Beijing Outstanding Young Scientist Program (No. JWZQ20240101007), the Beijing Natural Science Foundation (No. F261021) and the Beijing Frontier Research Center for Biological Structure. We sincerely thank Professor Wei Qin, Mr. Boyi Chen and Escugen Biotechnology for providing kind support.

## Author contributions

Y.R. and X.S. conceived and designed the project and supervised the project. Y.H. led and performed the main experimental work; T. L., C.H., X.Y., M.G., C.C., TL. L., C. B. and C.Z. contributed to the chemical synthesis, biological evaluation, cell culture, xenograft and μMap studies, etc; Y.H. drafted the manuscript; Y.R. and X.S. revised the manuscript.

